# Pan-cancer single-cell atlas defines cellular modules and exhausted CD8^+^ T-cell coupling in tumour microenvironments

**DOI:** 10.64898/2026.12.01.769934

**Authors:** Xin Xiong, Kun Wang, Haoyang Cai

## Abstract

Cellular modules describe groups of cell states whose proportions co-vary across tumours. Establishing reproducible modules requires a source-traceable atlas and explicit assessment of capture, annotation and factorisation choices. We assembled linked resources spanning a discovery collection of 4,676,787 cells from 54 GEO series and 1,322 samples, a uniformly reprocessed atlas of 4,720,931 cells from 72 sources, a 3.35-million-cell non-malignant tumour microenvironment view, and a reference of 1,974,309 cells in 44 identities. We used these resources to audit composition-based module discovery and identify reproducible cell-state combinations.

Source composition, frequency scaling, rank selection, network membership and annotation granularity each affected module content. An endothelial–pericyte module recovered the expected anatomical pairing in spatial transcriptomic data, with partial support from cell-resolved imaging. Curated re-annotation of 276,787 T cells identified a module centred on exhausted, tumour-reactive CD8⁺ T cells (Tex), linked separately to FOXP3⁺ regulatory T cells (Treg) and CXCL13⁺ peripheral-helper-like CD4⁺ T cells (Tph). The two CD4⁺ partners did not co-vary with each other. This configuration recurred in the separately built TME identity reference, was retained after removal of any contributing source, and was re-discovered de novo in two cohorts not used for discovery (pooled patient-level ρ = 0.53, 95% CI 0.17–0.76). The Treg–Tex correlation was absent in adjacent normal lung. A bulk Treg × Tex readout was not associated with immunotherapy response in two held-out cohorts; the Tph partner was not separable in bulk RNA.

Together, the atlas and audit define the conditions under which composition modules recur and resolve a Tex-centred combination with independently varying regulatory and helper partners. The atlas registry and analysis code provide a framework for subsequent spatial and clinical tests.

## Introduction

Cells in tumours do not vary independently. Particular immune, myeloid, stromal and vascular states expand and contract together across patients, and some form physically organised niches. This organisation has been described as spatially organised immune hubs [1], cell-state ecotypes [2] and, more recently, cellular modules defined by covariation of cell-population proportions across samples [3]. CoVarNet [3] infers such modules by non-smooth non-negative matrix factorisation (nsNMF) of a sample × sub-population frequency matrix, followed by a correlation network among the highest-loading members.

Composition-based modules are attractive because they can be computed from any annotated atlas. The same property makes them sensitive to how an atlas is built. Public single-cell studies differ in tissue handling, capture (whole tissue versus lineage-sorted fractions), depth and annotation, and pan-cancer atlases inherit these differences. Analytical defaults can also affect the output, including frequencies within parent lineages, zero-filling of uncaptured parents, per-node min–max scaling, a cophenetic rank rule and a top-N membership filter.

The original CoVarNet study addressed part of this by restricting factorisation to samples without cell-type enrichment [3]. A systematic audit of these dependencies on a large heterogeneous atlas has not been reported.

Here we describe a pan-cancer atlas assembled as linked, frozen resources, with every cell traceable to its source, capture and quality-control decision. We audit composition-module discovery one factor at a time and identify two reproducible combinations: a vascular endothelial–pericyte module, which provides an anatomically established positive control, and a module centred on exhausted CD8⁺ T cells with two independently varying CD4⁺ partners. Clinical and spatial tests of the second module are pre-registered for subsequent analysis.

## Results

### 1. A source-traceable pan-cancer atlas

The harmonised pan-cancer atlas spans 28 cancer labels across 72 sources (Fig. 1a). Its resolved TME identity reference contains 1,974,309 cells in eight major compartments and 44 identities (Fig. 1b,c), with native RNA marker support (Fig. 1d). The six linked resources have separately frozen cell sets, annotations and identifiers (Table 1); their cell totals are not additive.

**Figure 1.**
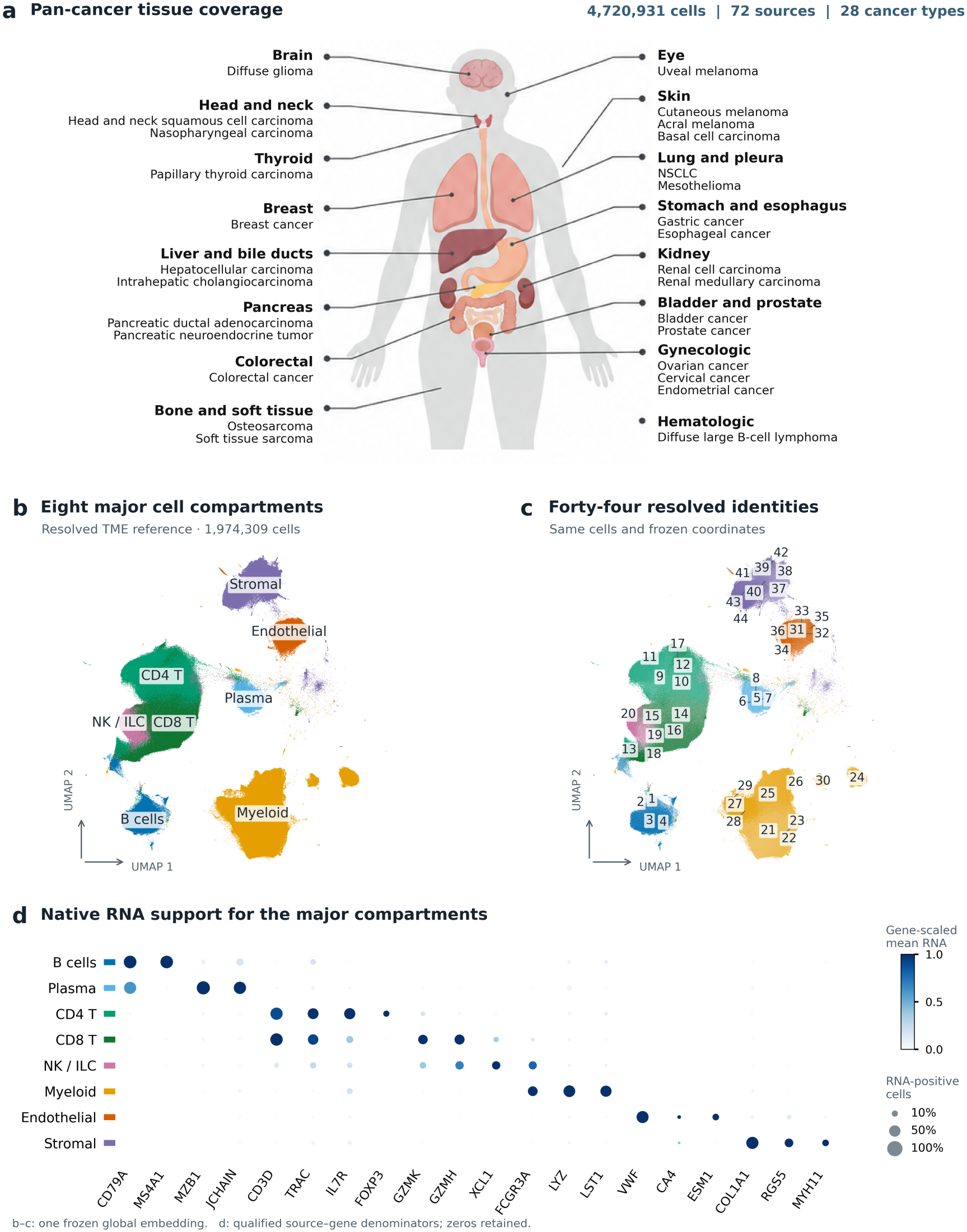
Pan-cancer tissue coverage and cellular identities. (a) The harmonised atlas contains 4,720,931 cells from 72 sources and 28 cancer labels, grouped by tissue or disease category. The anatomical schematic is an original illustration by Xin Xiong. (b,c) The same 1,974,309 resolved TME reference cells from 70 sources and 27 cancer labels, shown on the frozen global UMAP by eight major compartments (b) and 44 identities (c). Numbers match Table S3 and the companion key; all cells are shown. (d) Native RNA marker support: dot area indicates the RNA-positive fraction among eligible cells; colour indicates the per-gene scaled mean log1p expression after full-library normalisation to 10,000 counts. Identity means are weighted by eligible-cell counts, retaining zeros. Coverage and UMAP use the separately defined resources in Table 1.

**Table 1.**
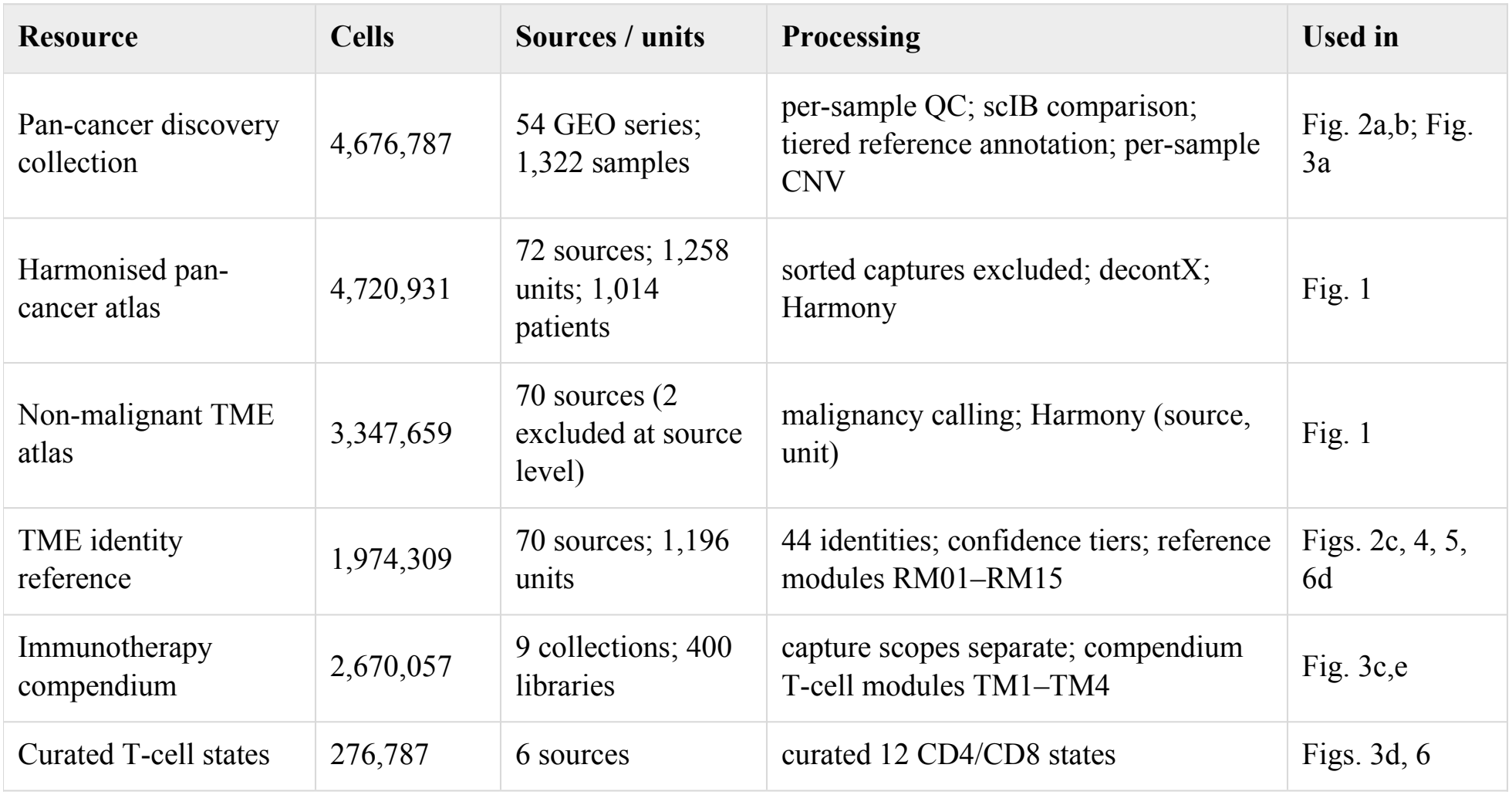
Atlas resources.

| **Resource** | **Cells** | **Sources / units** | **Processing** | **Used in** |
|---|---|---|---|---|
| Pan-cancer discovery collection | 4,676,787 | 54 GEO series; 1,322 samples | per-sample QC; scIB comparison; tiered reference annotation; per-sample CNV | Fig. 2a,b; Fig. 3a |
| Harmonised pan-cancer atlas | 4,720,931 | 72 sources; 1,258 units; 1,014 patients | sorted captures excluded; decontX; Harmony | Fig. 1 |
| Non-malignant TME atlas | 3,347,659 | 70 sources (2 excluded at source level) | malignancy calling; Harmony (source, unit) | Fig. 1 |
| TME identity reference | 1,974,309 | 70 sources; 1,196 units | 44 identities; confidence tiers; reference modules RM01–RM15 | Figs. 2c, 4, 5, 6d |
| Immunotherapy compendium | 2,670,057 | 9 collections; 400 libraries | capture scopes separate; compendium T-cell modules TM1–TM4 | Fig. 3c,e |
| Curated T-cell states | 276,787 | 6 sources | curated 12 CD4/CD8 states | Figs. 3d, 6 |

#### Pan-cancer discovery collection

The discovery collection comprises 54 GEO series, 43 cancer-type labels, 1,322 samples and 4,676,787 cells. It combines an initial integrated cohort (31 series, 1,963,745 cells) with 23 additional series processed independently. Adaptive per-sample quality control (strict and floor thresholds) and Scrublet doublet removal retained 2,713,042 of 3,282,991 cells from the new series. One series was excluded because only log-transformed values were available.

#### Integration choice

In the discovery collection, scIB metrics [4] evaluated source and sample mixing and broad-cell-class conservation on a shared 100,000-cell benchmark, with silhouette metrics computed on a 10,000-cell subset. With 40% weight on batch mixing and 60% on biological conservation, scores were 0.4917 for BBKNN, 0.4862 for scVI and 0.4807 for Harmony. BBKNN provided the graph for discovery-stage lineage re-clustering. The harmonised TME atlas used Harmony and was evaluated separately below.

#### Annotation and malignancy

Broad classes were arbitrated from author labels, whole-transcriptome marker scores and CellTypist [5] within its applicable scope. In the tiered reference annotation, 86.76% of cells qualified for strict broad-class analysis; the rest were boundary, pending or unresolved classes rather than forced labels. Malignancy was assessed per original sample with inferCNVpy and CopyKAT on 1,156,120 candidate and 2,465,967 reference cells.

#### Harmonised pan-cancer atlas

Data were re-ingested from raw counts under uniform rules: 72 sources, 28 cancer types, 1,258 sampling units, 1,014 patients and 4,720,931 cells. Lineage-sorted captures (FACS/MACS/CD45±) were excluded, whereas viability-only sorting was retained. Sources with extreme median depth or pre-filtered gene sets were excluded. Ambient RNA was estimated with decontX [6] (median contamination 3.7%).

#### Non-malignant TME atlas

Malignancy was called per unit with scATOMIC [7] and inferCNV, borrowing same-source reference cells when fewer than 200 were available: 1,214,740 malignant, 367,692 uncertain and 3,138,499 non-malignant cells.

#### Integration and diagnostics

Non-malignant cells were integrated with Harmony [8] over source and unit, giving 3,347,659 cells after scope exclusions. In a fixed 200,000-cell subset, the median neighbourhood LISI across sources rose from 4.27 to 12.82. The median same-source neighbour fraction fell from 34.8% to 6.7%, and same-compartment purity was maintained (median 100%).

#### TME identity reference

1,974,309 cells in 44 identities across eight parent compartments, 70 sources and 27 cancer labels. Identities carry confidence tiers (A, B, B2 and C1; 325,345 cells at tier C1) and native-RNA marker support with gene-specific denominators.

#### Immunotherapy compendium

A parallel resource of 2,670,057 cells from nine immunotherapy-related collections, with capture scopes (whole tumour, immune-enriched, blood, product) kept separate.

All resources share a registry of source, unit, patient key, capture, treatment and QC decisions. Cell- and patient-level objects remain in the research environment; aggregate tables, manifests and code are public (Data and Code availability).

### 2. Composition relationships within a cancer type depend on the contributing study

Composition modules assume that co-variation between two populations is a property of the tissue rather than of the study. We tested this directly in a high-resolution annotation of the discovery collection (172 populations). For pairs of populations measured in at least two series of the same cancer label, we estimated source-specific relationships with patient-block bootstrap intervals. Of 34 eligible pair groups, 14 had intervals above zero, 2 below zero and 18 spanning zero (Fig. 2b).

**Figure 2.**
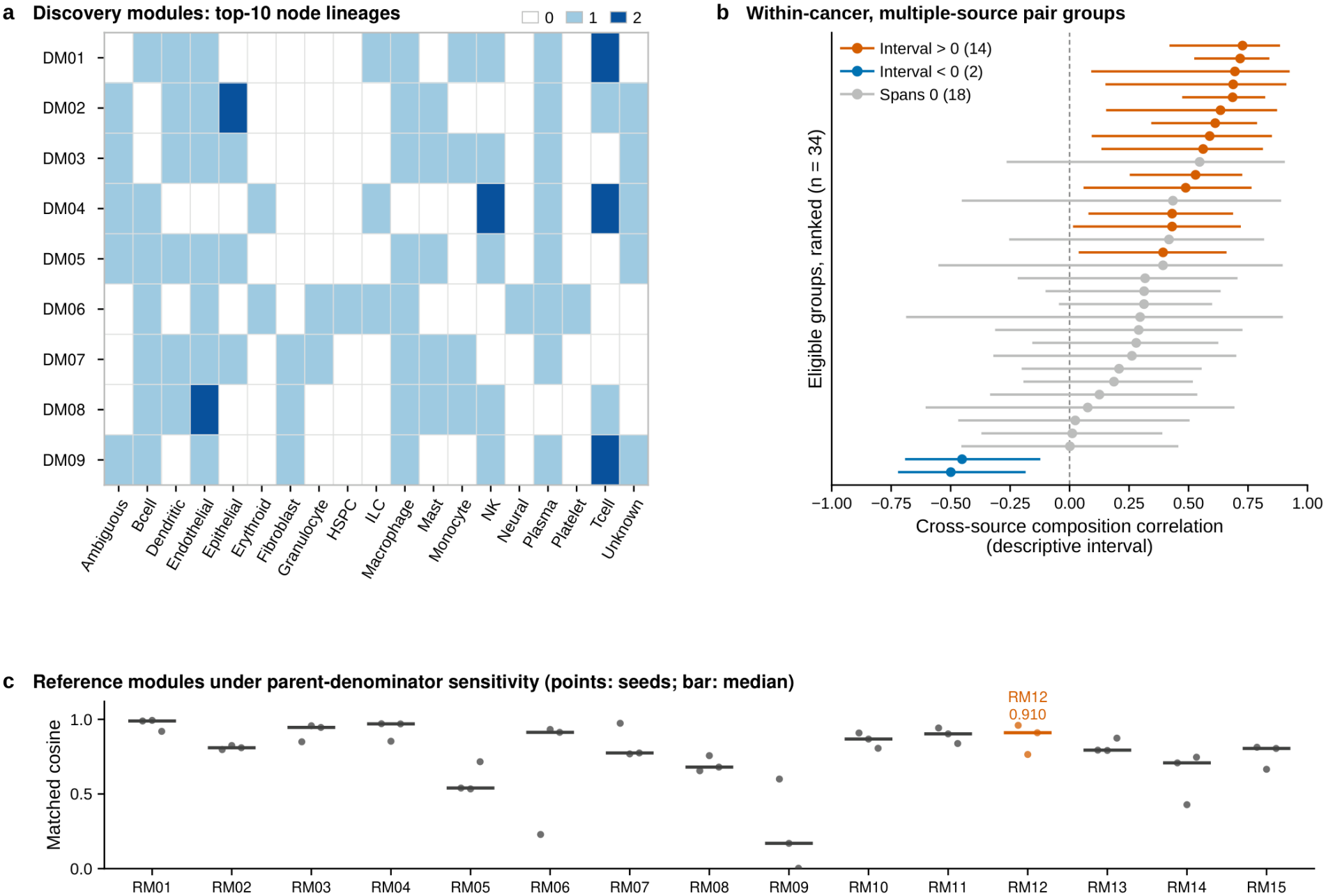
Composition relationships depend on source. (a) Lineages of the top-ten nodes of the discovery modules DM01–DM09. (b) All 34 within-cancer, multi-source pair groups with descriptive intervals: 14 above zero, 2 below and 18 spanning zero. (c) Matched cosines of the 15 reference modules under missing-parent-denominator perturbation (points, seeds; bar, median).

Capture adds a second dependency. In lineage-sorted data an uncaptured parent lineage appears as zero rather than as missing. Under CoVarNet’s zero-filling this can generate spurious co-variation across parents. We therefore excluded lineage-sorted captures from the harmonised pan-cancer atlas, and restricted the T-cell analyses below to lineage-internal frequencies, which are invariant to whole-sample CD45 or lymphocyte enrichment.

### 3. An audit of composition-module discovery

We examined each step of the CoVarNet procedure on real fits from this atlas, using the original runner unchanged wherever possible (Fig. 3; Table 2).

**Figure 3.**
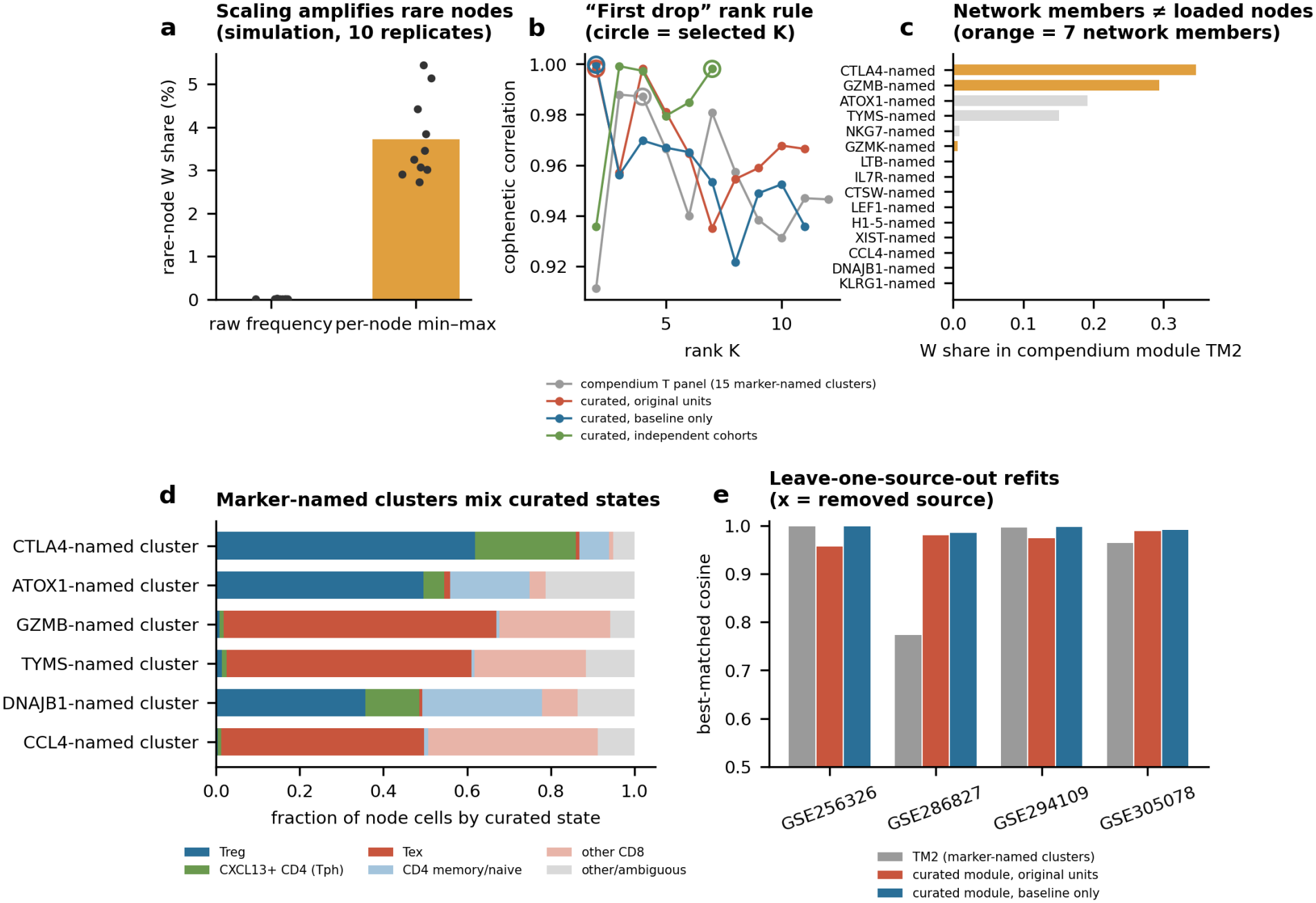
Audit of composition-module discovery. (a) Simulation: basis loading of three sparse noise nodes with raw versus per-node min–max-scaled frequencies (10 replicates). (b) Cophenetic correlation across ranks for the original marker-named T panel and three curated designs; circles mark the rank selected by the first-drop rule. (c) Basis-weight share of every node in the compendium T-cell module TM2; orange, the seven network members. (d) Curated-state composition of cells in six original marker-named nodes. (e) Best-matching cosine after removing each source, for TM2 and the curated module.

**Table 2.** Audit of composition-module discovery.

| **Factor** | **Observed in this atlas** | **Handling adopted** |
|---|---|---|
| Source dependence | 14/34 within-cancer multi-source groups >0; 2 <0; 18 span 0 | Source-specific estimates; leave-one-source refits |
| Capture | Uncaptured parents appear as zeros in lineage-sorted data | Exclude sorted captures; lineage-internal frequencies |
| Scaling | Min–max raises rare-noise loading (simulation 0% → 2.7–5.4%) | Flag sparse nodes; report raw-scale sensitivity |
| Rank rule | K=2 in curated T panels | Fixed-K sensitivity; K ≠ number of biological modules |
| Membership | 5/7 members of TM2 with W ≤0.007; loaded nodes excluded; Treg/Tex members of all 15 reference modules | Report basis weights; proportionate top-N |
| Annotation | CTLA4-named node = Treg + CXCL13<sup>+</sup> CD4<sup>+</sup>; stress/cycling nodes; cross-annotation activity r 0.09 | Curated identity without stress/cycle genes; reference labels as cross-check |
| Replication unit | Seeds, settings and sections are not independent | Source removal; re-discovery in held-out cohorts |

#### Scaling (Fig. 3a)

Per-node min–max scaling gives every population the same numerical range regardless of abundance. In a simulation with three true modules and three sparse noise populations, rare-noise populations carried essentially no basis loading with raw frequencies, but 2.7–5.4% after min–max scaling (10 replicates). In the nine-module model of the discovery collection (discovery modules DM01–DM09; Fig. 2a), unresolved granulocyte, HSPC and platelet nodes were among the highest-loading members of two modules.

#### Rank (Fig. 3b)

The rule “largest rank before the first material drop in cophenetic correlation” selected K=2 in both curated discovery designs and K=4 on the original marker-named T-cell nodes. With K=2 and sample activities summing to a constant, the two “modules” form a single contrast axis.

#### Membership (Fig. 3c)

Members are the top-N nodes by loading that are connected in a global correlation network. In the original compendium T-cell module TM2 (15 nodes, top-N=10), five of seven network members had basis weights ≤0.007. Two nodes with substantial weight (ATOX1-named, 0.19; TYMS-named, 0.15) were not members. In the TME identity reference, Treg and Tex nodes were members of all 15 reference modules (Fig. 4), so membership alone does not localise a population to a module.

**Figure 4.**
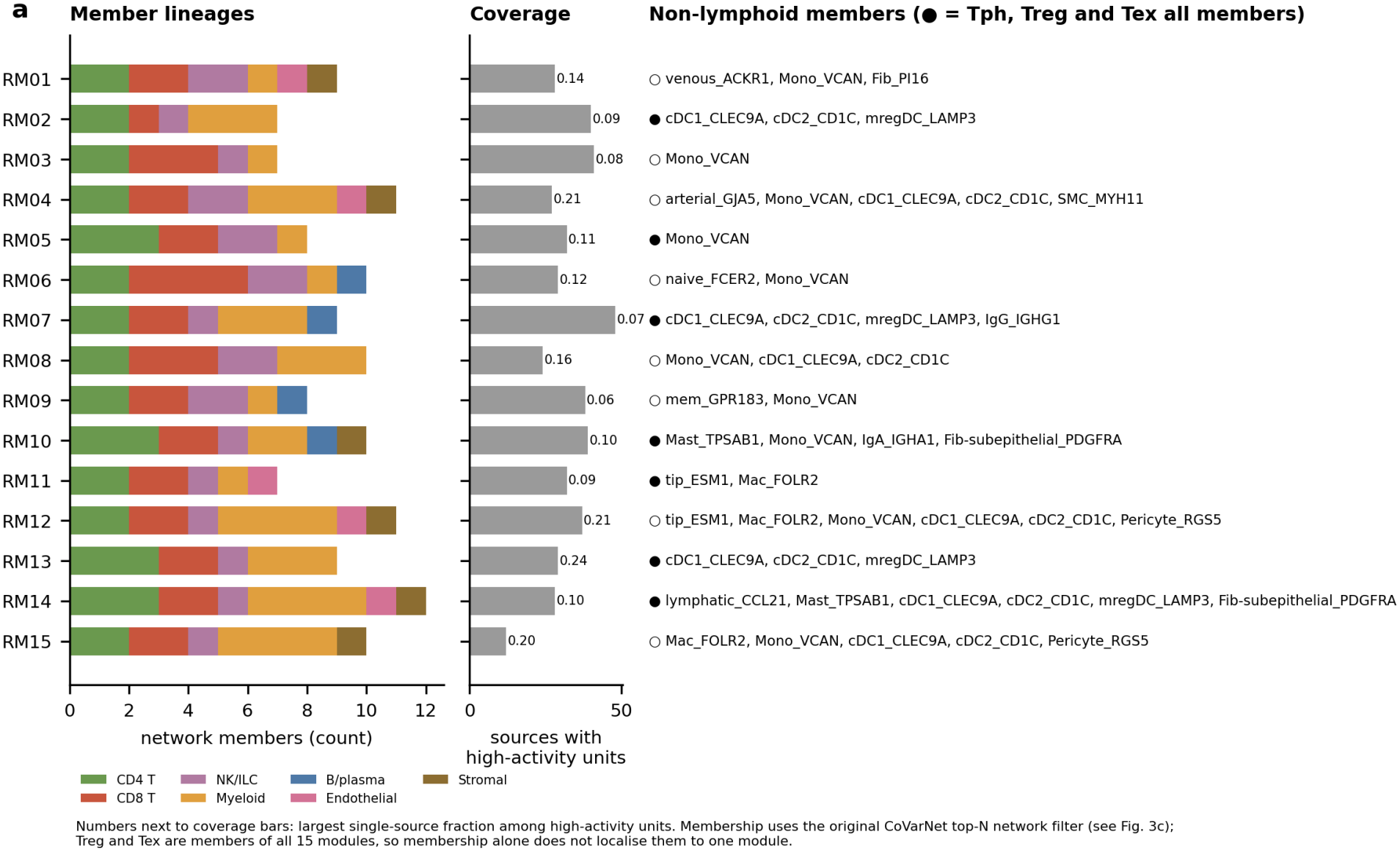
Catalogue of the 15 reference modules. Member lineages, number of sources with high-activity units (with the largest single-source share), and non-lymphoid members. Filled circles mark modules containing the Tph, Treg and Tex nodes. Membership uses the default top-N filter.

#### Annotation granularity (Fig. 3d)

The compendium T-cell nodes had been named after the single most specific gene of each Leiden cluster. On re-annotation (Section 6), the CTLA4-named node combined Treg (62%) with CXCL13⁺ CD4⁺ T cells (24%); the ATOX1-named node was half Treg (50%) and predominantly cycling; and the DNAJB1- and CCL4-named nodes comprised dissociation-stress states of mixed identity.

In a separate panel analysis of eligible TME samples, two annotation schemes applied to the same cells at K=4 gave a basis cosine of 0.715 but a sample-activity correlation of only 0.090.

#### Source dominance (Fig. 3e)

Removing GSE286827, the largest contributing study, reduced the best-matching cosine of TM2 to 0.77. The curated module described below remained at ≥0.956 after removal of any source.

#### Replication units

Seeds, model settings and multiple sections from one patient perturb the same data and were not counted as replication. Leave-one-source refits and de novo re-discovery in cohorts not used for discovery were used instead.

### 4. A catalogue of reference modules in the TME identity reference

Applying CoVarNet with the published configuration to the TME identity reference (1,196 units; nsNMF ranks 2–20; cophenetic interior-peak rule) gave 15 reference modules (RM01–RM15). We report the complete catalogue of 15 modules (Fig. 4; Supplementary Table S1). For each module, we report member lineages, the number of sources with high-activity units, the largest single-source share, and stability under missing-parent-denominator perturbation (median matched cosine 0.17–0.99 across modules over three seeds; Fig. 2c).

#### Recurrent vascular and myeloid themes

Several modules combine T/NK states with distinct vascular or myeloid contexts: ACKR1⁺ venous endothelium with PI16⁺ fibroblasts (RM01); arterial endothelium with smooth muscle (RM04); ESM1-named tip-like endothelium with FOLR2⁺ macrophages, with or without RGS5⁺ pericytes (RM11, RM12); and dendritic-cell-rich modules containing mregDC (RM02, RM07, RM13, RM14).

#### A stable T-cell network substructure

In the global network, the Tex node was linked to both the Treg node and the CXCL13⁺ Tfh-like CD4⁺ node, and all three were linked to CD56bright NK cells. There was no Treg–CXCL13⁺ CD4⁺ edge (Fig. 6d). The three T-cell nodes were all members in 7 of 15 modules.

### 5. Positive control: an endothelial–pericyte module recovers a known adjacency in tissue

Because composition modules reflect co-variation across samples, not proximity, we first asked whether a module with an anatomically expected pairing is recovered in spatial data. RM12, the tip endothelial–pericyte module, contains an ESM1-named tip-like endothelial node and an RGS5-named pericyte node, which are expected to be adjacent around vessels.

Across four Visium sections from breast cancer (two sections) and clear-cell renal cell carcinoma (two sections), reference-inferred abundances (cell2location [9]) of tip-like endothelial cells and pericytes were positively rank-correlated after adjustment for total and epithelial abundance (partial ρ 0.443–0.569; Fig. 5a,b).

**Figure 5.**
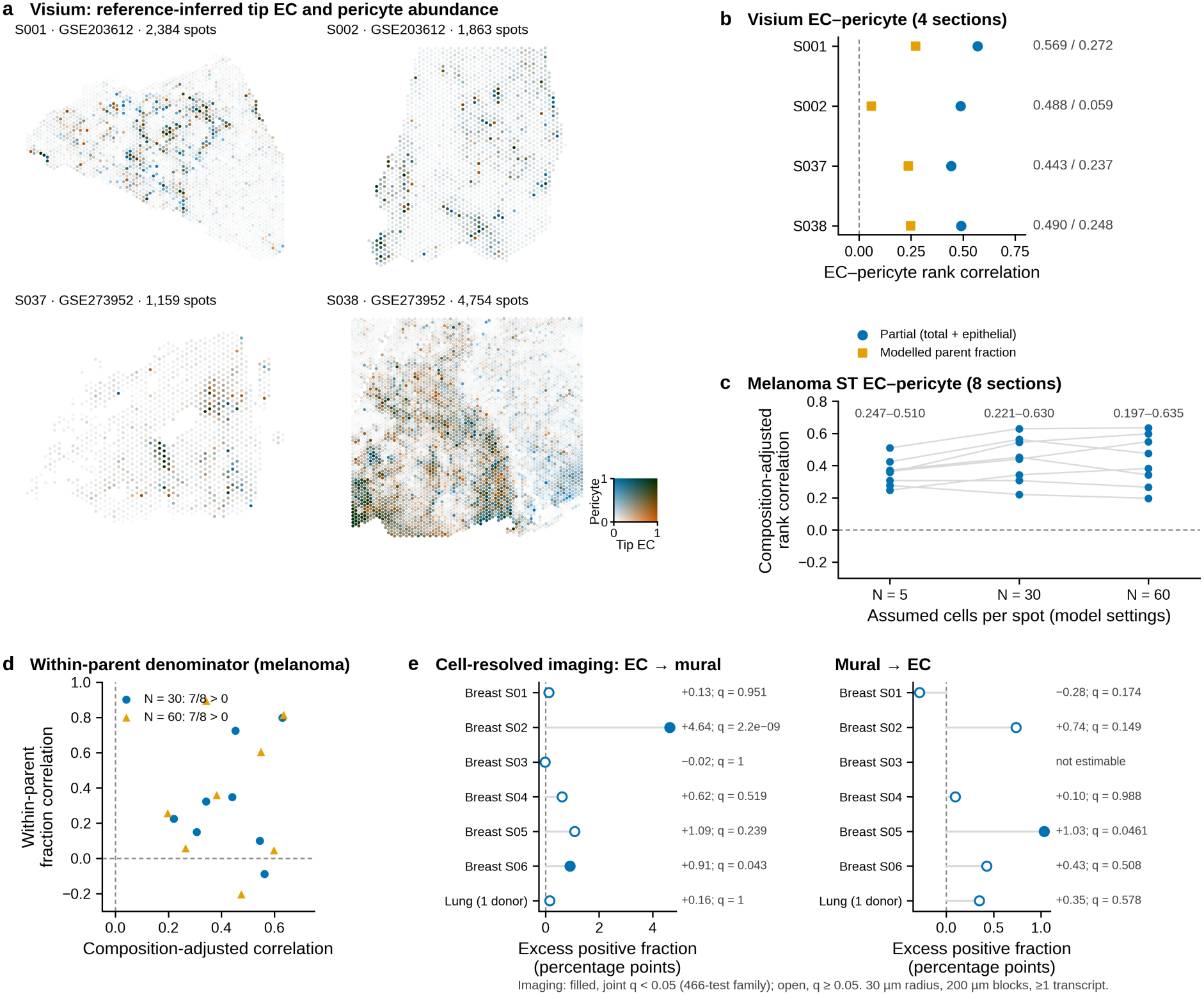
Endothelial–pericyte positive control. (a) Reference-inferred tip-like endothelial and pericyte abundance in two breast cancer and two clear-cell renal cell carcinoma Visium sections. (b) Partial rank correlations. (c) Composition-adjusted correlations in eight melanoma sections at three density settings (model variants, not replicates). (d) Within-parent denominator sensitivity. (e) Cell-resolved imaging: excess neighbour fractions with joint q values; filled, q<0.05.

#### Melanoma spatial transcriptomics

All eight sections from Thrane et al. [10] were positive at each of three cell-density settings (composition-adjusted ρ 0.197–0.635; Fig. 5c). The density settings are model variants of the same data, not replicates.

#### Cell-resolved imaging

Support was partial: three of 13 estimable directional comparisons exceeded the composition-preserving null (excess 0.9–4.6 percentage points; joint q<0.05), and neither lung comparison did (Fig. 5e).

These results establish spatial recovery of an expected endothelial–pericyte structural pairing. Testing a three-way vascular–macrophage hub or a communication mechanism requires additional evidence.

### 6. A T-cell module centred on exhausted CD8⁺ T cells with two independent CD4⁺ partners

#### Curated re-annotation

To remove the annotation artefacts identified in Section 3, we re-clustered 276,787 T cells from six sources. Four had contributed to compendium module discovery; GSE169246 (triple-negative breast cancer, CD45-enriched) and GSE176021 (non-small cell lung cancer, lymphocyte-enriched) had not.

#### Identity features

Stress, cell-cycle, TCR/immunoglobulin, sex-linked and mitochondrial/ribosomal genes were excluded from identity features; cycling, interferon response and stress were recorded as state flags.

#### Labelling

Labels used marker detection, 18 marker programmes and CellTypist majority voting. CellTypist labelled the CXCL13⁺ CD4⁺ cluster (CXCL13 55%, PDCD1 48%, FOXP3 5%) as Treg, so reference labels were used only as cross-checks.

#### The Tex state

The CD8⁺ state corresponding to the original GZMB-named node was exhausted and tumour-reactive: CXCL13 59%, HAVCR2 47%, ENTPD1 37%, LAYN 28%, ITGAE 57%.

#### Patient-level coupling

Using lineage-internal denominators (Treg/all CD4⁺; Tex/all CD8⁺), which avoid the closure of whole-T proportions, we pre-specified the test and support criterion before analysis. Treg and Tex fractions were positively correlated in every tumour stratum (Fig. 6a; Table 3). In discovery strata, correlations were 0.42 in head and neck cancer (26 patients), 0.61 in clear-cell renal carcinoma (13 patients) and 0.31 in triple-negative breast cancer (32 sample units). In the two cohorts not used for discovery, correlations were 0.63 and 0.43 (13 and 15 patients, respectively), with a pooled ρ of 0.53 (95% CI 0.17–0.76).

**Figure 6.**
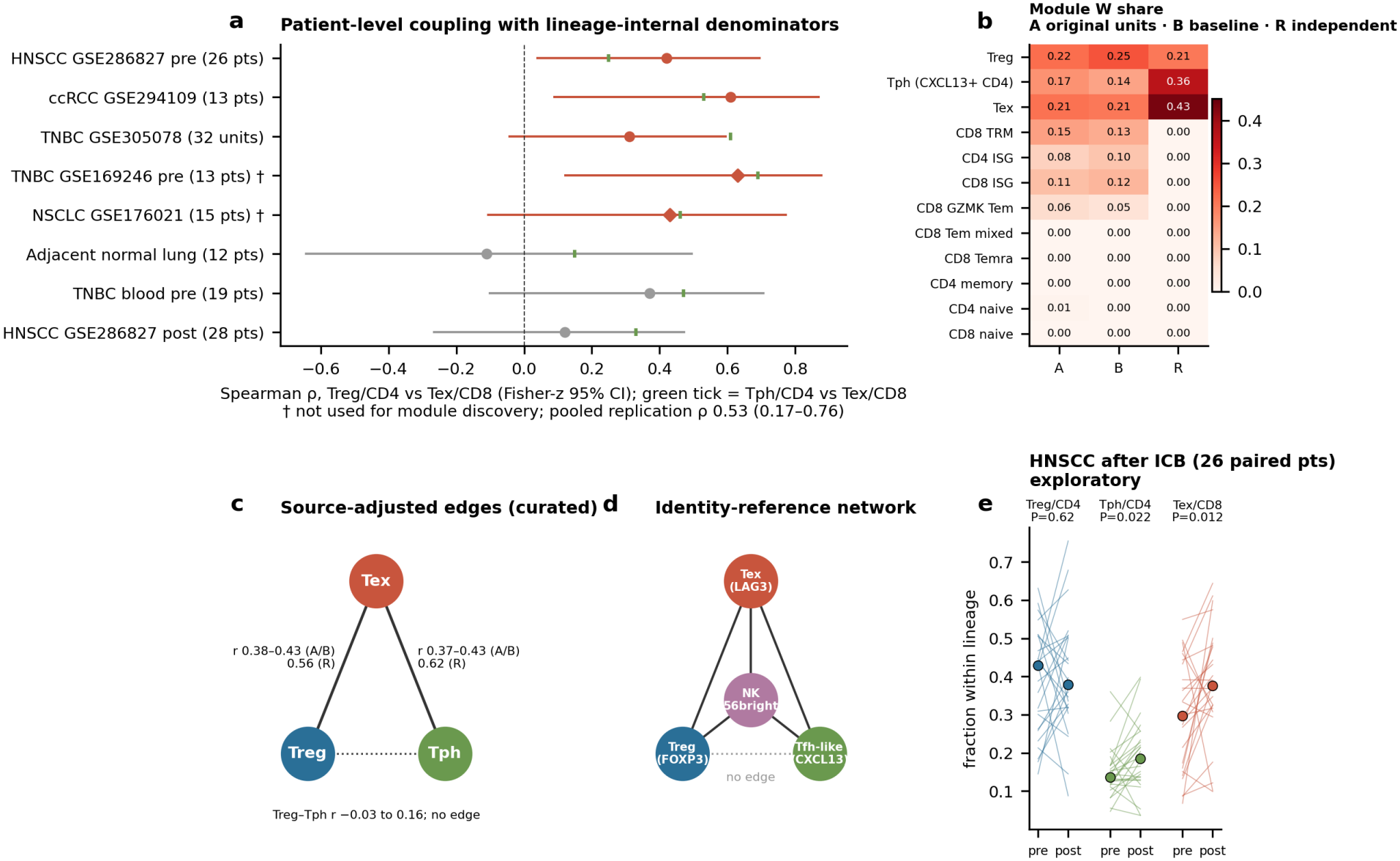
A Tex-centred T-cell module with two independent CD4⁺ partners. (a) Patient-level Spearman correlations of Treg/CD4 with Tex/CD8 (Fisher-z 95% CI); green ticks, Tph/CD4 with Tex/CD8; †, cohorts not used for discovery. (b) Basis-weight shares of the re-discovered module in designs A (original units), B (baseline only) and R (independent cohorts). (c) Source-adjusted edges among Treg, Tph and Tex in the curated analysis. (d) The corresponding substructure in the global network of the separately built TME identity reference. (e) Paired pre/post fractions in head and neck cancer after checkpoint blockade (exploratory).

**Table 3.**
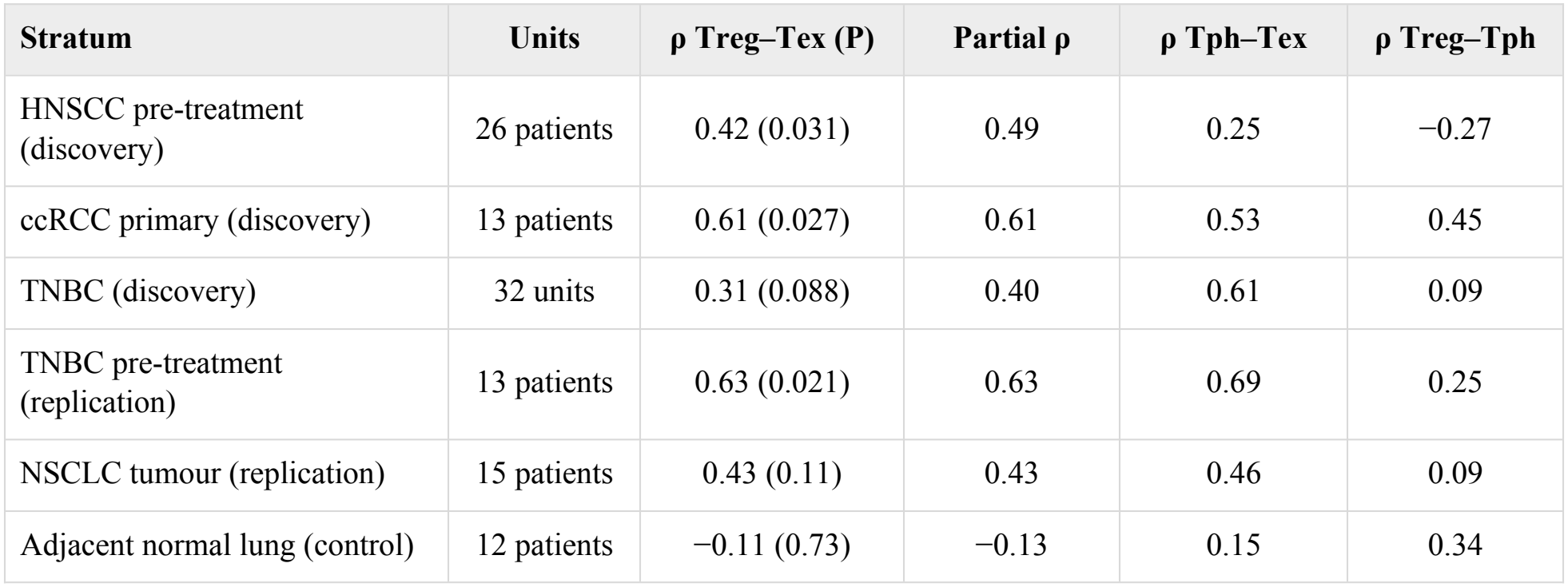
Patient-level Treg/CD4 versus Tex/CD8 coupling.

| **Stratum** | **Units** | **ρ Treg–Tex (P)** | **Partial ρ** | **ρ Tph–Tex** | **ρ Treg–Tph** |
|---|---|---|---|---|---|
| HNSCC pre-treatment (discovery) | 26 patients | 0.42 (0.031) | 0.49 | 0.25 | −0.27 |
| ccRCC primary (discovery) | 13 patients | 0.61 (0.027) | 0.61 | 0.53 | 0.45 |
| TNBC (discovery) | 32 units | 0.31 (0.088) | 0.40 | 0.61 | 0.09 |
| TNBC pre-treatment (replication) | 13 patients | 0.63 (0.021) | 0.63 | 0.69 | 0.25 |
| NSCLC tumour (replication) | 15 patients | 0.43 (0.11) | 0.43 | 0.46 | 0.09 |
| Adjacent normal lung (control) | 12 patients | −0.11 (0.73) | −0.13 | 0.15 | 0.34 |

The pre-specified criterion was met. Correlations were retained after adjustment for stress-state content and sampled cell number. Tex was the most positively correlated CD8⁺ partner of Treg in four of five tumour strata; Treg was neutral or negatively correlated with GZMK⁺ effector-memory, Temra and naive CD8⁺ fractions. In adjacent normal lung the correlation was absent (ρ −0.11; 12 patients).

#### Re-discovery by CoVarNet

We re-ran the original CoVarNet runner, unchanged, on 12 curated CD4⁺/CD8⁺ states in three designs (Fig. 6b): A, the original units; B, pre-treatment or untreated units only; and R, the two independent cohorts only.

In A and B the rank rule selected K=2. One module carried Treg (W share 0.22–0.25), Tex (0.21) and Tph (0.14–0.17), with smaller TRM and interferon-response components; the other carried memory, naive and effector-memory states. With a stricter membership filter or the original rank (K=4), the module reduced to Treg, Tph and Tex in all three designs. Removal of any source left a best-matching cosine of ≥0.956. In design R, a module comprising Tex (0.43), Tph (0.36) and Treg (0.21) was re-discovered de novo (cosine with discovery 0.78–0.81).

#### Network structure

Source-adjusted edges linked Treg to Tex (r 0.38–0.43 in discovery; 0.56 in replication) and Tph to Tex (0.37–0.43; 0.62), whereas Treg and Tph were uncorrelated (−0.03 to 0.16; Fig. 6c). The same configuration — Tex linked to Treg and to CXCL13⁺ CD4⁺ cells, with no Treg–CXCL13⁺ CD4⁺ edge — was present in the global network of the separately built TME identity reference (Fig. 6d). The reference differs from the immunotherapy compendium in sources, integration and annotation. The TME identity reference and the immunotherapy compendium shared three GEO series: GSE256326, GSE294109 and GSE305078.

#### Treatment (exploratory)

In head and neck cancer treated with neoadjuvant immune checkpoint blockade (26 patients with paired samples), Tph/CD4⁺ (median change +0.05, P=0.022) and Tex/CD8⁺ (+0.08, P=0.012) increased, whereas Treg/CD4⁺ did not (P=0.62; Fig. 6e). The Treg–Tex correlation fell from 0.42 to 0.14, while Tph–Tex was maintained. The change was not statistically supported (bootstrap interval −0.84 to +0.34). A paired triple-negative breast cancer cohort (10 patients) showed the same direction with wide intervals.

#### Bulk RNA readouts

We pre-specified a bulk readout with arm genes selected by a fixed single-cell specificity rule and without outcome data: Treg — FOXP3, IL2RA, IKZF2, CCR8, IL1R2; Tex — LAG3, CD8A, CD8B. No Tph gene passed the rule, because CXCL13, PDCD1 and ICOS are shared with Tex and CXCR5 is expressed by B cells.

#### Held-out cohorts

In two melanoma anti-PD-1 cohorts never used in this project, the joint readout was not associated with response (pooled OR 1.34, 0.68–2.65; Supplementary Fig. S1). It added no information beyond an established T-cell-inflamed signature [11] in any cohort.

#### Previously analysed cohorts

Nominal associations in previously analysed cohorts did not survive correction across the pre-specified family.

Composition modules are therefore not interchangeable with bulk expression signatures. In particular, the Tph partner of this module cannot be measured in bulk RNA.

## Discussion

Composition modules are a compact description of how tumour microenvironments are organised. This atlas shows that the description is conditional on decisions made upstream. Study of origin, capture design, annotation granularity, scaling, rank and membership rules each changed which populations a module contained. The audit resolved features that a single fit would not distinguish: a seven-member module whose basis rested on two nodes; marker-named clusters combining regulatory, helper-like, cycling and stress states; and a rank rule reducing curated panels to a single contrast.

The audit (Fig. 3; Table 2) and source-traceable registry provide a framework for module discovery in heterogeneous atlases. This framework excludes lineage-sorted captures, uses lineage-internal frequencies, curates identity after removing stress and cell-cycle genes, reports basis weights alongside membership, and evaluates recurrence by source removal and re-discovery in held-out cohorts.

Two modules survived these controls. The endothelial–pericyte module behaves as a positive control: it recovers an expected anatomical pairing across spatial platforms, which supports the spatial-mapping pipeline without implying new vascular biology.

The T-cell module is more informative. Co-enrichment of regulatory and exhausted CD8⁺ T cells in inflamed tumours has been reported [12,13]. Our data refine that picture in two ways. First, the structure is centred on Tex rather than on a regulatory–cytotoxic pair: the “cytotoxic” partner in earlier marker-named analyses was an exhausted, CXCL13⁺, tissue-resident-like state. Second, the CD4⁺ accompaniment of Tex separates into two axes that vary independently across tumours: FOXP3⁺ Treg and CXCL13⁺ Tph.

The same configuration appeared in two separately built resources, survived removal of any source, was re-discovered in two cohorts not used for discovery, and was absent from adjacent normal lung. The independence of the two CD4⁺ partners suggests that suppressive and helper responses to a tumour-reactive CD8⁺ compartment are set separately in each tumour.

The interpretation follows the study’s observational scope. Independent patient counts per stratum range from 13 to 26, and one discovery source uses sample units without verified patient identity. Annotation is manual at cluster level; the Tph state has not been confirmed by TCR clonotype or protein data, and the TME identity reference includes lower-confidence tier-C1 assignments. Spatial support for the vascular module is partial and lacks histological registration. The treatment-associated change in Treg–Tex coupling is not statistically supported, and the bulk readout did not generalise, partly because Tph is not separable in bulk RNA.

Pre-registered next tests. The following analyses specify prospective tests and falsification criteria:

1. In paired pre-/on-treatment single-cell cohorts with response labels, the Tex–Tph coupling is maintained and the Tex–Treg coupling weakens after checkpoint blockade. Falsified if the Tex–Treg change interval excludes a decrease in two cohorts.
2. In tissue imaging with CD3, FOXP3, CD8, PD-1/TIM-3 and CXCL13, Treg and Tph occupy distinct Tex-adjacent neighbourhoods. Falsified if their Tex-neighbourhood enrichments are indistinguishable from a composition-preserving null.
3. Single-cell-deconvolved Tph and Treg fractions, not bulk signatures, are tested against clinical endpoints in held-out cohorts.
4. The endothelial–pericyte co-localisation is confirmed after histological registration, and a three-way hub with FOLR2⁺ macrophages is tested against a structural null.

## Methods

### Registry and data sources

Public datasets were identified from GEO and author repositories; inclusion, exclusion and capture decisions are recorded per source and unit (Supplementary Table S2). Each resource is frozen with its cell index, annotation, code commit and file checksums. Resources share accessions but were processed independently, and totals are not combined.

### Pan-cancer discovery collection

#### Quality control

Per-sample adaptive thresholds were applied to mitochondrial fraction, total counts and detected genes at two levels (476 strict and 73 floor units). Scrublet doublet removal excluded 13,821 cells (∼0.6%).

#### Gene space and integration

The gene intersection across cohorts comprised 10,432 genes. We selected 4,000 seurat_v3 highly variable genes by series and computed 50 principal components. Harmony, BBKNN and scVI were compared using scib-metrics (total = 0.4 × batch + 0.6 × biology). The BBKNN graph was used for lineage re-clustering.

#### Annotation

Broad classes were arbitrated from author labels, marker scores computed on whole-transcriptome library sizes, and CellTypist Immune_All_Low as supporting evidence within immune lineages. Unknown, Ambiguous and boundary classes were permitted. The tiered reference annotation requires two concordant negative markers to establish a competing programme.

#### Malignancy

Per-sample inferCNVpy and CopyKAT were applied to raw counts, with tiered evidence.

### Harmonised pan-cancer atlas, malignancy calling and non-malignant TME atlas

#### Source inclusion

Lineage-sorted captures were excluded; viability-only FACS was retained. Sources were excluded if median UMI was <1/3 or >3× the cross-source median, if fewer than 15,000 genes were measured, or if fewer than three patients were available.

#### Harmonised pan-cancer atlas

decontX was applied to raw counts per unit, followed by log1p(CP10k) transformation, selection of 4,000 seurat_v3 highly variable genes, Harmony integration over source and UMAP embedding.

#### Malignancy calling

For each unit, we performed Leiden clustering on raw counts, assigned lineages from cluster marker means, and applied scATOMIC 2.0.3 and inferCNV 1.18.1 with in-unit immune/stromal references, borrowing same-source references to 400 cells when fewer than 200 were available. Thresholds were set at the 99th percentile of control cells for CNV score and correlation. A cell was called malignant if both scATOMIC and CNV agreed; discordant cells were retained as uncertain and flagged.

#### Non-malignant TME atlas

Non-malignant and flagged cells were retained. Highly variable genes were recomputed on TME cells, followed by Harmony integration over source (θ = 2) and unit (θ = 1). Diagnostics used a fixed 200,000-cell subset.

### TME identity reference and reference modules

#### Population reconciliation

The frozen populations were reconciled as follows: 3,347,659 TME cells → 2,779,785 working-label cells → 1,991,919 tier-qualified cells → 1,974,309 cells in 44 resolved identities (3,010 plasma cells with unresolved isotype set aside).

#### Composition modules

Subtype counts were divided by frozen parent totals in 1,196 units. nsNMF was evaluated at ranks 2–20 with 30 starts and up to 2,000 iterations; K = 15 was selected by the pre-specified cophenetic interior-peak rule. Network edges required Pearson r > 0.2 and FDR ≤ 0.05; membership used top-N = 15 with the CoVarNet specificity filter [3].

#### Stability

Missing-parent-denominator perturbation was evaluated over three seeds.

### Audit analyses

#### Scaling simulation

The simulation comprised 12 nodes × 200 samples, with three modules of three nodes, gamma-distributed activities and three sparse noise nodes. KL-NMF (K = 3) was applied to raw and row-wise min–max-scaled frequencies over 10 replicates.

#### Original fits

Rank surveys, basis weights, network members and leave-one-source refits were read from the frozen compendium T-cell fit (TM1–TM4).

#### Within-cancer source dependence

Analyses were stratified by GSE × cancer × sample class, requiring ≥20 cells in both parents and ≥10 observations per stratum. Spearman effects were estimated with 2,000 patient-block bootstrap replicates; each pair group required ≥2 series.

### Curated T-cell states

#### Cell selection

Discovery sources contributed the composition-eligible cells of the four compendium discovery sources. Replication sources comprised GSE169246 and the lymphocyte-enriched samples of GSE176021; ex vivo stimulated samples were excluded. Primary-annotation exclusions and residual doublets were removed from all sources, and at most 1,000 cells were sampled per sample.

#### Preprocessing and clustering

We selected 5,000 highly variable genes by source and removed stress, cell-cycle, TCR/IG, sex-linked and mitochondrial/ribosomal genes, retaining 4,609 features. We computed 40 principal components and applied Harmony over source (θ = 2) and sample (θ = 1), followed by a 30-neighbour graph and Leiden clustering at resolution 1.5.

#### Reference labels

CellTypist 1.7.1 Immune_All_Low/High was applied with majority voting over clusters.

#### Labelling

Clusters were labelled from marker detection and scores. Cells in mixed-lineage clusters were assigned to CD8 if CD8A or CD8B was detected, and to CD4 if CD4 or CD40LG was detected without CD8. Cycling cells were assigned to Treg if FOXP3 or IL2RA was detected without CD8, and to Tex if CD8 and Tex-scored.

### Patient-level coupling and CoVarNet re-discovery

#### Coupling statistics

Treg/CD4 and Tex/CD8 fractions were calculated per patient (per unit for one source without verified patient keys), requiring ≥50 CD4⁺ and ≥50 CD8⁺ curated cells. Spearman correlations were estimated within each source and stratum. Partial rank correlations adjusted for stress-flag fraction and log T-cell count. Replication cohorts were pooled using Fisher-z transformation. The test and criterion were recorded before analysis.

#### CoVarNet

We used the original runner (SHA256 d2abc9db…) with CoVarNet R source (commit e59b314), R 4.3.3 and NMF 0.28. Frequencies were calculated within CD4 and CD8 lineages, using units with ≥20 cells of each lineage. Sensitivity runs used top-N=3 and K=4. Modules were compared by cosine similarity of basis columns.

### Treatment comparison and bulk readouts

#### Single-cell pre/post comparisons

Paired patients were analysed using Wilcoxon signed-rank tests. Differences in Spearman correlation were assessed by paired-patient bootstrap with 2,000 replicates.

#### Arm gene selection

Genes were required to have detection ≥25% in the target state, mean expression ≥2× that in the other arm states, and mean expression ≥3× that in every listed non-T lineage of the discovery tumours.

#### Scoring and models

Within-cohort percentile scores were adjusted for a pan-T score (CD3D, CD3E, TRAC). Logistic regression was used for CR/PR versus SD/PD, and Cox regression for OS and PFS. Analyses used pre-treatment samples only.

#### Cohorts

Liu 2019 [14] and Gide 2019 [15] were held out; additional cohorts were IMvigor210 [16], Riaz 2017 [17] and Hugo 2016 [18]. All were obtained from the iAtlas-harmonised studies [19] in cBioPortal [20,21]. SU2C-MARK [22] was obtained from author Zenodo record 11179623 and restricted to author QC “Keep” samples.

#### Analysis

The primary test was an inverse-variance pooled OR over the held-out cohorts. BH correction was applied over the 36-slot pre-specified family.

### Statistics and reporting

All analyses are observational. q values are reported within pre-specified families. Non-estimable positions are retained. Seeds, model settings and sections from one patient are not counted as replication.

## Data availability

### Source accessions

All GEO and repository accessions are listed in Supplementary Table S2.

**Public in the project repository** (https://github.com/XX-114514/Pancancer_log): aggregate tables, resource manifests, module catalogues and checksums.

Supplementary Tables S1b and S1c report basis-weight shares and source-adjusted edge statistics, respectively. Cell-level objects, patient-level records and full fitted model objects are retained in the research environment and are available from the corresponding authors on reasonable request.

### Clinical cohorts

IMvigor210, Liu 2019, Gide 2019, Riaz 2017 and Hugo 2016 were obtained from cBioPortal (iAtlas-harmonised studies); SU2C-MARK from Zenodo (https://doi.org/10.5281/zenodo.11179623). Breast cancer Visium data are available under GSE203612 (GSM6177599 and GSM6177601), and clear-cell renal cell carcinoma Visium data under GSE273952 (GSM8440294 and GSM8440295). The original melanoma spatial transcriptomics data from Thrane et al. [10] are available at https://zenodo.org/records/8215682. The processed melanoma input used here was obtained from the spatialGE_Data repository (https://github.com/FridleyLab/spatialGE_Data). Breast cancer Xenium data were obtained from the dataset of van der Leij and Swarbrick (https://doi.org/10.5281/zenodo.18917100). Lung cancer Xenium data were obtained from the 10x Genomics Post-Xenium FFPE human lung cancer dataset (Experiment 2, Xenium Prime 5K; https://www.10xgenomics.com/datasets/xenium-human-lung-cancer-post-xenium-technote).

## Code availability

Figure and supplementary-table scripts for this version are available in Pancancer_code (https://github.com/XX-114514/Pancancer_code/tree/1e2a2ee140bb22399fcc35c2144ab0701eaf36ef/preprint_v3). Upstream analysis records and selected workflow scripts are available in Pancancer_log (https://github.com/XX-114514/Pancancer_log/tree/54b3003cfa120bf34185471a5b26862c0f041dff). Both repositories are released under the MIT License. The cited snapshots differ from the analysis commits (Pancancer_code 6cfb98c; Pancancer_log e8ff2e1) only by the added licence file and, for Pancancer_log, submission log notes. No archival DOI is listed for this code release.

## Ethics

This study was a secondary computational analysis of publicly available, de-identified human datasets. No participants were recruited, and no new human specimens or identifiable participant information were collected for this study.

## Author contributions, funding, competing interests

### Author contributions

Xin Xiong led the study, curated and processed the datasets, performed the computational analyses, validated the results, prepared the figures, and wrote the original draft. Kun Wang supervised the work, assisted with data analysis and interpretation, and contributed to manuscript writing and revision. Haoyang Cai provided the research direction, acquired funding, and reviewed the manuscript.

### Funding

This work was supported by the National Natural Science Foundation of China [32170648] and the Sichuan Science and Technology Program [2025NSFJQ0039].

---

**Supplementary Figure S1.**
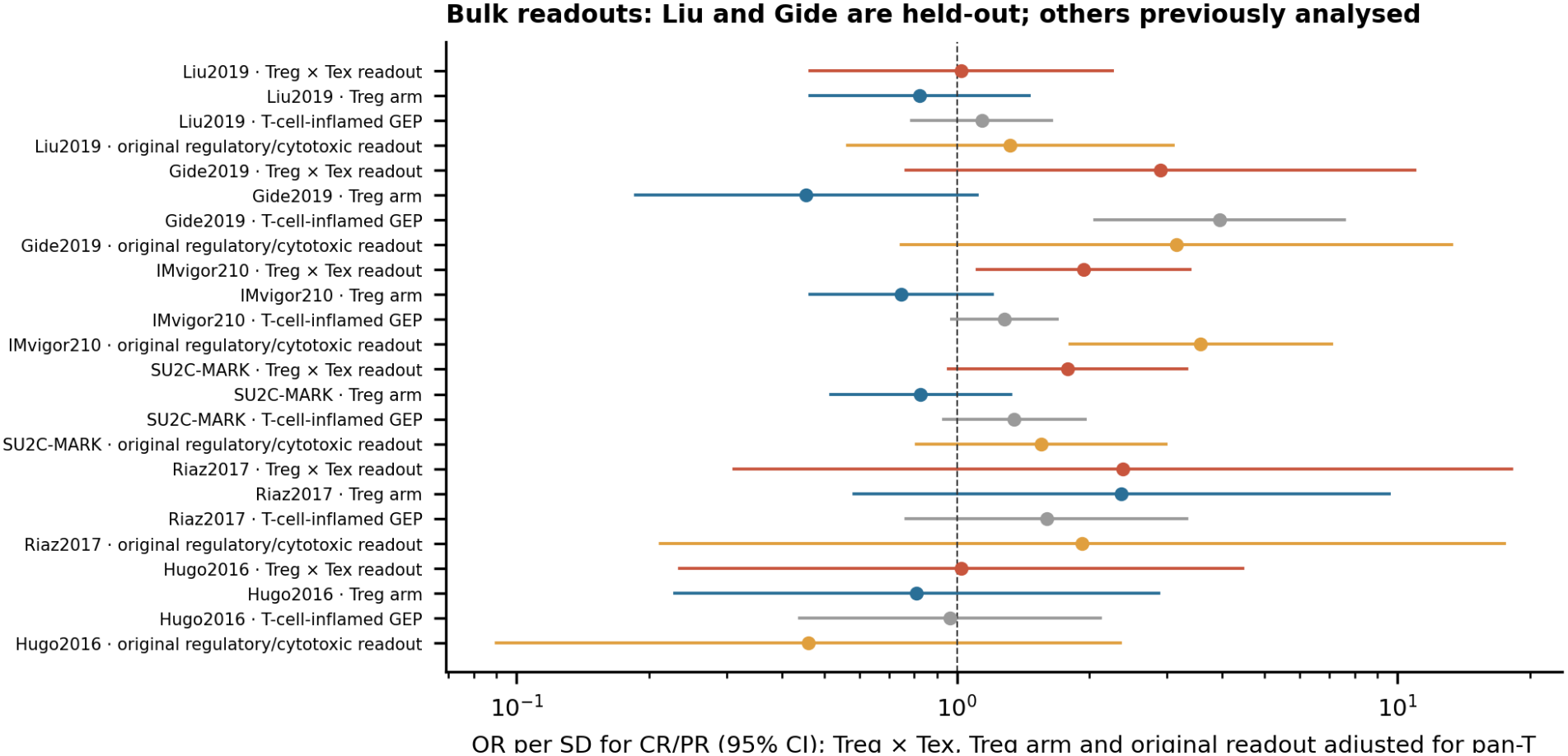
Bulk readouts. Odds ratios per SD for response; Liu 2019 and Gide 2019 are held-out; other cohorts were previously analysed.

